# Clinical validation of continuous home cage digital measures in three mouse models of systemic inflammation

**DOI:** 10.64898/2026.12.08.771486

**Authors:** Natalie A. Bratcher-Petersen, Muneer G. Hasham, Marcel M. van Gaalen, Philip A. Gerrard, Alessia Guidi, Alberto Brugnoli, Laura R. Schaevitz, Camille N. Berger-Liedtka, Michael C. Saul, Vivek Kumar

## Abstract

Systemic inflammation alters behavior and physiology, yet preclinical studies usually track it with intermittent endpoints such as body weight and clinical scores. Continuous home cage monitoring fills these gaps, but whether its measures reflect disease biology is rarely tested. We applied a clinical validation framework to home cage measures of activity, feeding, huddling, and respiratory rate in three mouse models. In graft-versus-host disease, activity and feeding fell during the dark cycle in mice with elevated inflammatory cytokines, and day-3 dark-cycle activity distinguished individual allogeneic from syngeneic recipients better than body weight or body condition. In cancer cachexia, increased huddling and reduced activity preceded a rise in respiratory rate, and a sustained activity decline flagged 10 of 11 mice that developed systemic illness before humane endpoint. After lipopolysaccharide challenge, activity suppression deepened with dose, whereas respiratory rate rose only at the highest dose. These findings support the clinical validation of home cage measures for detecting and interpreting systemic inflammation in these models. With greater temporal resolution than intermittent assessments, these measures could inform sampling design, dose selection, and humane endpoints.

**Summary statement:** Home cage measures of activity, feeding, huddling and respiratory rate track cytokine, clinical and tumor endpoints in three mouse models of systemic inflammation and identify affected individual mice.

## INTRODUCTION

Systemic inflammatory and immune responses underlie a broad range of conditions, from autoimmune and inflammatory disorders to cancer and infectious disease (Dantzer et al., 2008; Medzhitov, 2008). These responses unfold over time and involve behavior, physiology, and immune function together, reflecting the state of the whole organism rather than any single organ or pathway. In preclinical models, however, responses are usually tracked with sparse, intermittent endpoints: body weight, clinical scores and blood samples collected once daily or less. These endpoints remain essential but provide limited information about when a response begins, how it progresses, which physiological systems it engages, and when it resolves.

Automated home cage monitoring offers a way to fill this gap. Home cage measurement systems quantify behavior and physiology continuously in the animal’s own cage, without handling or transferring to a test apparatus, which has been reported to reduce stress (Voikar and Gaburro, 2020; Kahnau et al., 2023). They capture circadian patterns and transient events that scheduled observations miss and reduce measurement artifacts associated with experimental intervention (Coravos et al., 2020). Because many measures are recorded in the same animals, home cage data can in principle show how inflammatory disease is expressed across behavioral and physiological systems over time.

Continuous data alone, however, do not make a measure interpretable (Goldsack et al., 2020; Baran et al., 2025). A signal that changes during disease is not necessarily a valid indicator of disease biology. Many studies have shown that home cage measures are technically feasible and sensitive to experimental manipulation, including LPS-induced sickness (Ahloy-Dallaire et al., 2019; Vagima et al., 2020; Hasriadi et al., 2021) and chemotherapy toxicity (Terry et al., 2023), but few have tested whether they reflect identifiable biological processes within a defined context of use (Voikar and Gaburro, 2020; Kahnau et al., 2023; Baran et al., 2025). In human biomarker science, this question is addressed by clinical validation, which establishes that a measure is fit-for-purpose for its intended use (FDA-NIH Biomarker Working Group, 2016; Goldsack et al., 2020). The V3 framework (verification, analytical validation and clinical validation), was developed to evaluate digital measures for use in human clinical trials and has since been adapted for preclinical research as the In Vivo V3 framework (Baran et al., 2025) (Box 1).

Here, we applied this framework to home cage measures of activity, feeding, huddling, and respiratory rate, within a defined context of use: the detection, characterization, and interpretation of systemic inflammatory responses in preclinical mouse models. Each of three models, chosen to span distinct disease mechanisms, tested one dimension of clinical validity and showed that home cage measures added information that intermittent endpoints could not provide. In an acute graft-versus-host disease (GvHD) model, we tested biological alignment between home cage measures and immune-mediated disease confirmed by cytokine profiling and clinical scoring. Change was concentrated in the active dark cycle, with smaller differences in the light cycle on days 3 to 5. In the day-3 dark cycle, which ended on the morning of day 4, activity separated individual allogeneic from syngeneic recipients almost completely, while body weight and body condition recorded that morning did so only partly—a difference detectable with roughly a third to half as many mice per group. In CT-26 tumor-induced cancer cachexia, we tested system-level integration, asking whether measures from different physiological domains changed in a coordinated but non-redundant way. Huddling, activity and respiratory rate changed in an ordered sequence in tumor bearing mice. A sustained activity decline identified individual mice developing systemic illness days before humane endpoints. In a lipopolysaccharide (LPS) dose-response study, we tested responsiveness to perturbation. Activity suppression deepened with dose and lasted longest at the highest dose, whereas respiratory rate responded only at the highest dose.

#### Box 1. Clinical validation of home cage measures

The V3 framework distinguishes three levels of evidence for a digital measure (Goldsack et al., 2020; Baran et al., 2025). **Verification** establishes that a technology captures and stores raw data accurately. **Analytical validation** establishes that algorithms convert raw sensor data into derived measures accurately and precisely. In this framework, the sensitivity and specificity of the measurement itself are established during analytical validation. **Clinical validation** demonstrates that a measure “adequately identifies, measures, or predicts a meaningful clinical, biological, physical, functional state or experience in the specified animal cohort and context of use” (Baran et al., 2025). Here, we additionally report how well home cage measures discriminate disease state in individual animals (Tables 1 and 2). Verification and analytical validation of the platform used here have been reported previously (Schaevitz et al., 2026); this study addresses clinical validation only.

##### Context of use

Detecting, characterizing and interpreting behavioral and physiological responses to systemic inflammatory challenges in preclinical mouse models.

##### Criteria

Home cage measures were considered clinically valid within this context of use if their changes (1) aligned with independently confirmed disease states, such as cytokine profiles, body condition and body weight; (2) reflected coordinated engagement of multiple physiological systems rather than isolated change in a single parameter; (3) changed in proportion to the strength of the perturbation; (4) distinguished affected from control animals at the level of individual mice; and (5) could be explained by established disease biology.

##### Validation dimensions

V3 does not prescribe how clinical validation evidence is organized. We grouped it into three dimensions, each reflecting elements described by Baran et al. (2025): biological alignment (linking measures to independently confirmed pathobiology), system-level integration (coordinated change across physiological systems), and responsiveness (change in proportion to the strength of the perturbation).

##### Scope

Clinical validation establishes that measures are biologically interpretable. It is a prerequisite for, but does not itself demonstrate, improved decision-making, which requires separate prospective assessment.

## RESULTS

We monitored mice continuously in their home cages in three models of systemic inflammation: acute graft-versus-host disease (Fig. 1), CT-26 cancer cachexia (Fig. 2) and lipopolysaccharide-induced inflammation (Fig. 3). In each model, home cage measures were compared with independent biological and clinical endpoints. Full statistical output is given in Tables S1–S13.

**Fig. 1.**
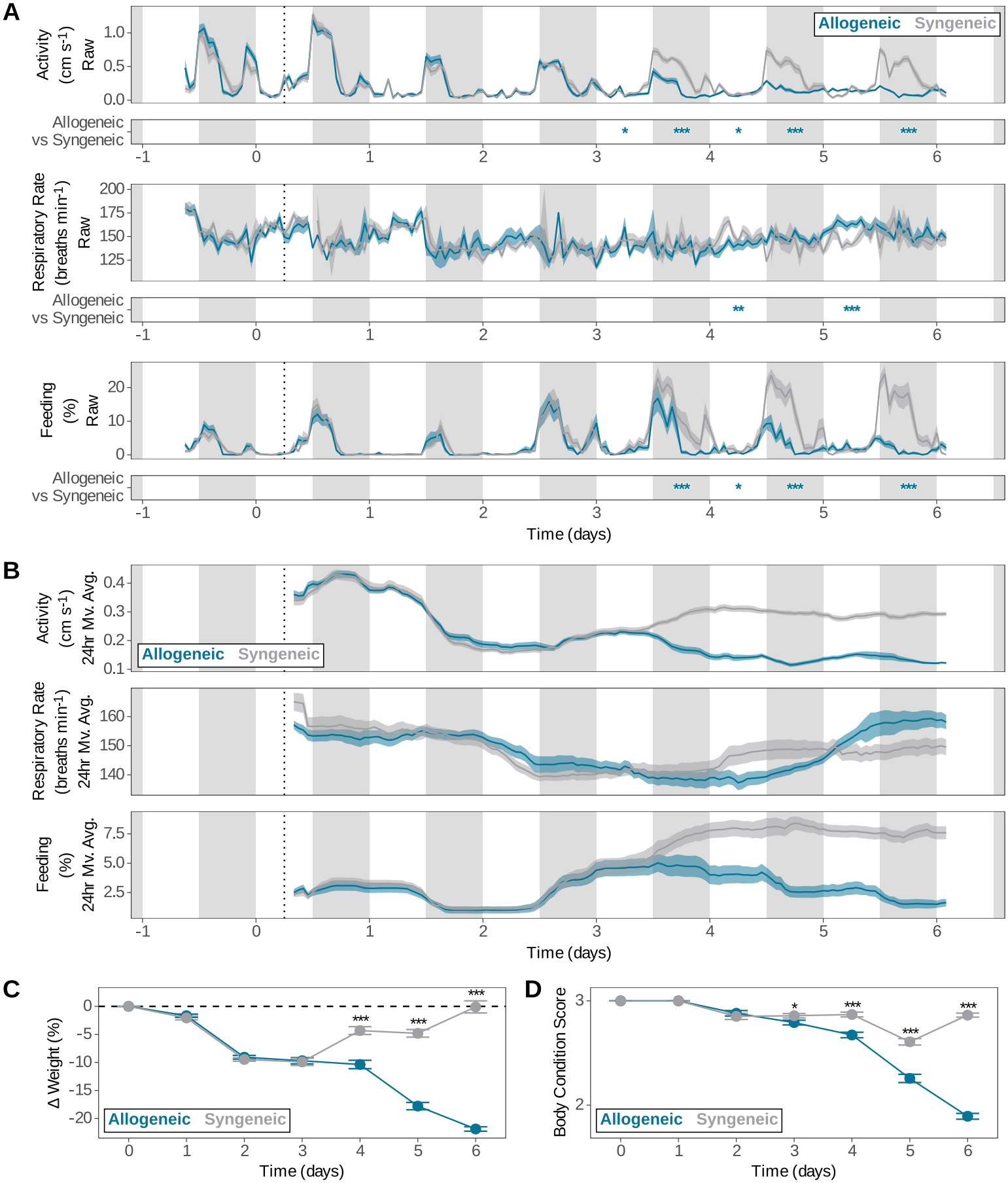
GvHD model: biological alignment of home cage measures with immune-mediated disease. (A) Raw time series of activity (cm s⁻¹), respiratory rate (breaths min⁻¹), and % time feeding in allogeneic recipients and syngeneic controls. The dashed vertical line marks cell transfer; grey shading marks dark cycles. Asterisks in the strip beneath each measure mark allogeneic vs syngeneic differences within 12-h light/dark bins (linear mixed-effects model with estimated marginal means; *FDR < 0.05, **FDR < 0.01, ***FDR < 0.001). (B) The same measures as centered 24-h moving averages. (C) Change in body weight (% of day-0 weight). (D) Body condition score. In (C) and (D), asterisks mark between-group differences on each day (linear mixed-effects model with multivariate t-adjusted contrasts; *p < 0.05, ***p < 0.001). Time series show mean±s.e.m.; n = 42 per group (two replicates of 21). Replicate 2 allogeneic recipients were euthanized on the afternoon of day 5; their home cage records end at removal, so the day-5 dark cycle in (A) and (B) is from replicate 1 allogeneic recipients only. Terminal cytokine concentrations are given in Table 3.

**Fig. 2.**
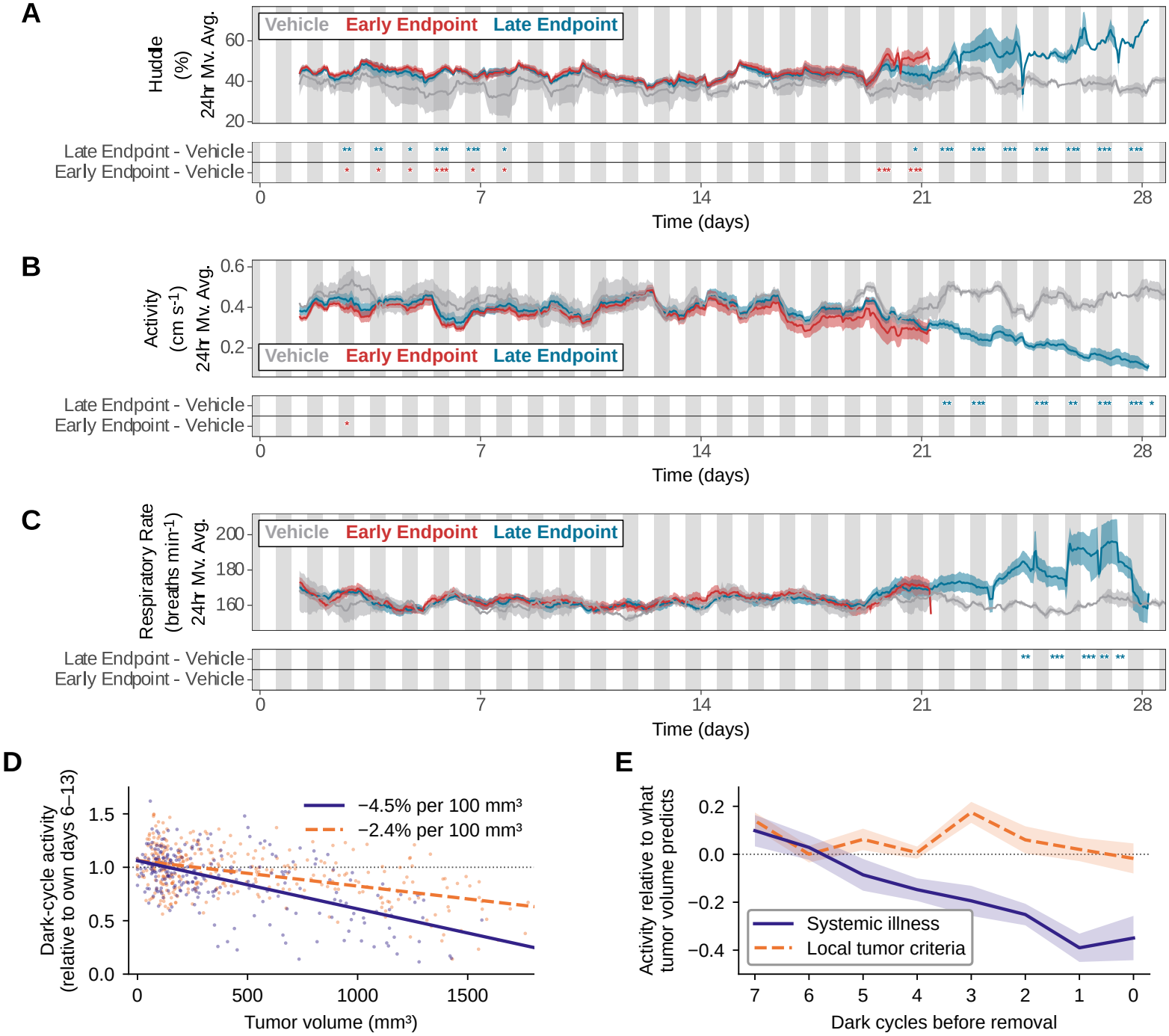
Cachexia model: coordinated multi-system change and its relation to individual tumor burden. (A) Time spent huddled with cage mates (%; singly housed mice excluded), (B) activity (cm s⁻¹), and (C) respiratory rate (breaths min⁻¹) in vehicle, early-endpoint, and late-endpoint groups, shown as centered 24-h moving averages (mean ± s.e.m.); raw hourly traces are shown in Fig. S1. Grey shading marks dark cycles. Asterisks in the strips beneath each panel mark differences from vehicle within 12-h light/dark bins (linear mixed-effects model with estimated marginal means; *FDR < 0.05, **FDR < 0.01, ***FDR < 0.001). (D) Dark-cycle activity relative to each mouse’s own mean over the dark cycles of days 6–13, plotted against interpolated tumor volume, for mice later removed for systemic illness or for local tumor criteria (595 dark cycles from 27 mice). Points are individual dark cycles; lines show the fitted slope for each group from a linear mixed-effects model with a random intercept for animal. (E) Dark-cycle activity relative to that predicted by tumor volume, aligned to each mouse’s removal (0, the last dark cycle before removal), for the same two groups (mean ± s.e.m.). Panels A–C include only uniform-treatment cages: n = 15 late-endpoint and 12 early-endpoint mice (27 CT-26 mice in 10 cages) and 6 vehicle mice in 2 cages. Panels D and E include the same 27 CT-26 mice (11 systemic illness, 16 local tumor criteria). Tumor growth and survival are shown in Fig. S2. Terminal cytokine concentrations are given in Table 3.

**Fig. 3.**
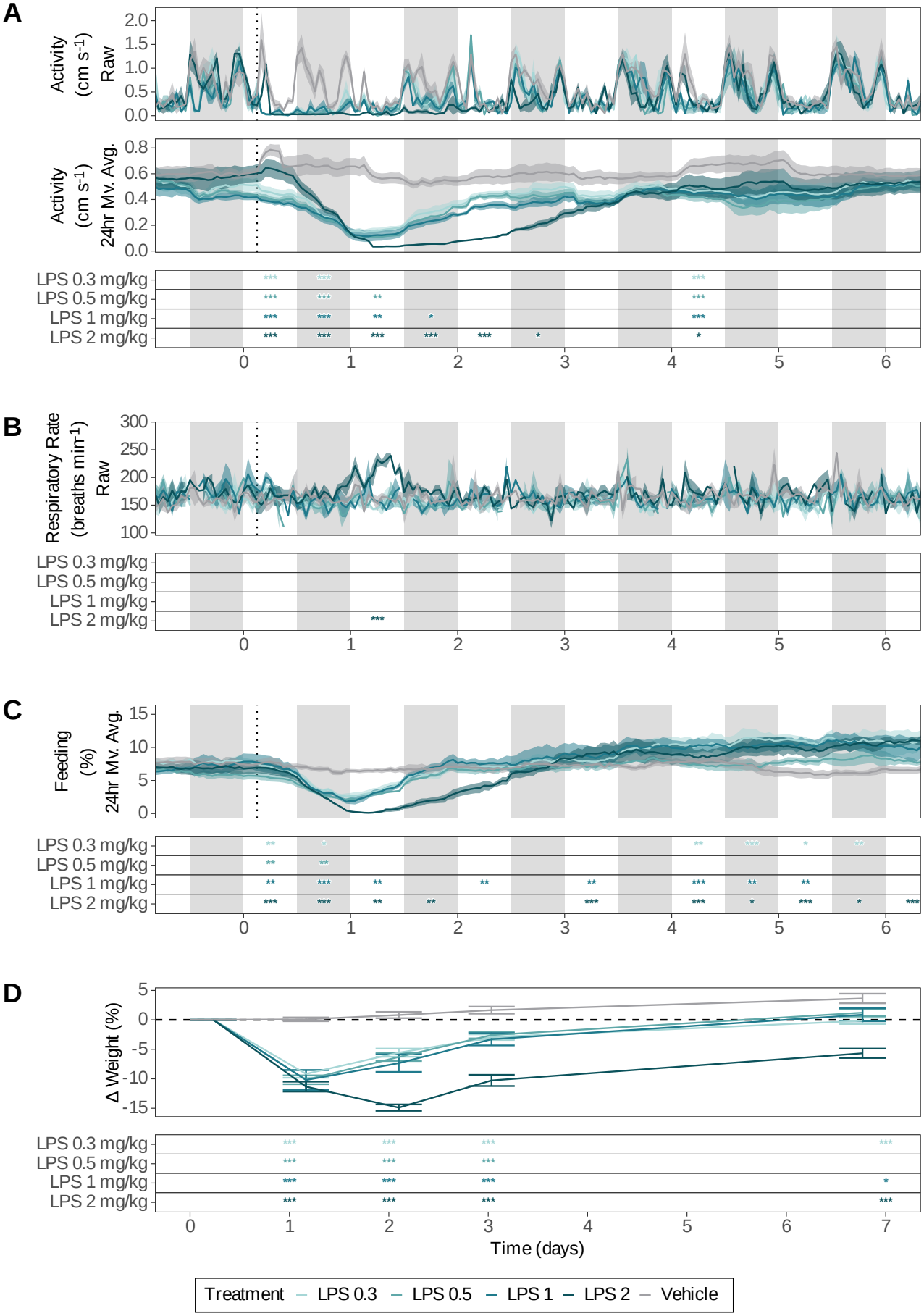
LPS dose-response model: dose-dependence and temporal dynamics of home cage measures. (A) Activity (cm s⁻¹) as the raw time series (top) and centered 24-h moving average (bottom) for vehicle and LPS 0.3, 0.5, 1.0, and 2.0 mg/kg groups. The dotted vertical line marks LPS injection; grey shading marks dark cycles. Asterisks mark differences from vehicle within 12-h light/dark bins (linear mixed-effects model with estimated marginal means; *FDR < 0.05, **FDR < 0.01, ***FDR < 0.001). (B) Raw respiratory rate (breaths min⁻¹); groups and annotation as in (A). (C) Percent time feeding as a centered 24-h moving average; annotation as in (A). (D) Change in body weight (% of day-0 weight) on days 0–3 and 7; asterisks mark differences from vehicle (mixed-effects model with Dunnett’s multiple comparisons test; **p < 0.01, ****p < 0.0001). Data are mean±s.e.m.; n = 9 per LPS group and 14 vehicle.

**Table 1.** Discrimination of individual allogeneic from syngeneic recipients in the GvHD model on day 3 and clinical measures on day 4.

| **Measure** | **AUC, replicate 1** | **AUC, replicate 2** | **AUC, both replicates** | **Replicate 1 threshold in replicate 2: sensitivity, specificity** | **Cross-validated in replicate 1: sensitivity, specificity** |
|---|---|---|---|---|---|
| Dark-cycle activity | 0.99 (0.95–1.00) | 1.00 (1.00–1.00) | 0.99 (0.98–1.00) | 19/21, 21/21 | 19/21, 20/21 |
| Dark-cycle feeding | 0.64 (0.41–0.85) | 0.88 (0.69–0.99) | 0.76 (0.61–0.88) | 16/21, 16/21 | 11/21, 15/21 |
| Light-cycle activity | 0.87 (0.59–1.00) | 0.62 (0.35–0.87) | 0.71 (0.51–0.88) | – | – |
| Body weight (% of day 0) | 0.84 (0.71–0.90) | 0.86 (0.74–0.95) | 0.82 (0.71–0.92) | 20/21, 11/21 | 15/21, 17/21 |
| Body condition score | 0.83 (0.75–0.91) | 0.78 (0.64–0.90) | 0.78 (0.68–0.88) | 20/21, 6/21 | 18/21, 16/21 |

n = 21 allogeneic and 21 syngeneic recipients per replicate (7 cages per group). AUC, area under the receiver operating characteristic curve (0.5, no discrimination; 1, complete separation), with 95% CI from 2,000 cage-level bootstrap resamples. Dark-cycle values are from the day-3 dark cycle, which ended on the morning of day 4, when body weight and body condition score were recorded. Sensitivity, allogeneic recipients correctly classified; specificity, syngeneic recipients correctly classified. Thresholds maximized the Youden index in replicate 1 and were applied unchanged to replicate 2 (day-3 dark-cycle activity, ≤0.28 cm s<sup>−1</sup> classified as allogeneic); cross-validated values use leave-one-cage-out selection within replicate 1. Other days are given in Tables S5 and S6.

**Table 2.**
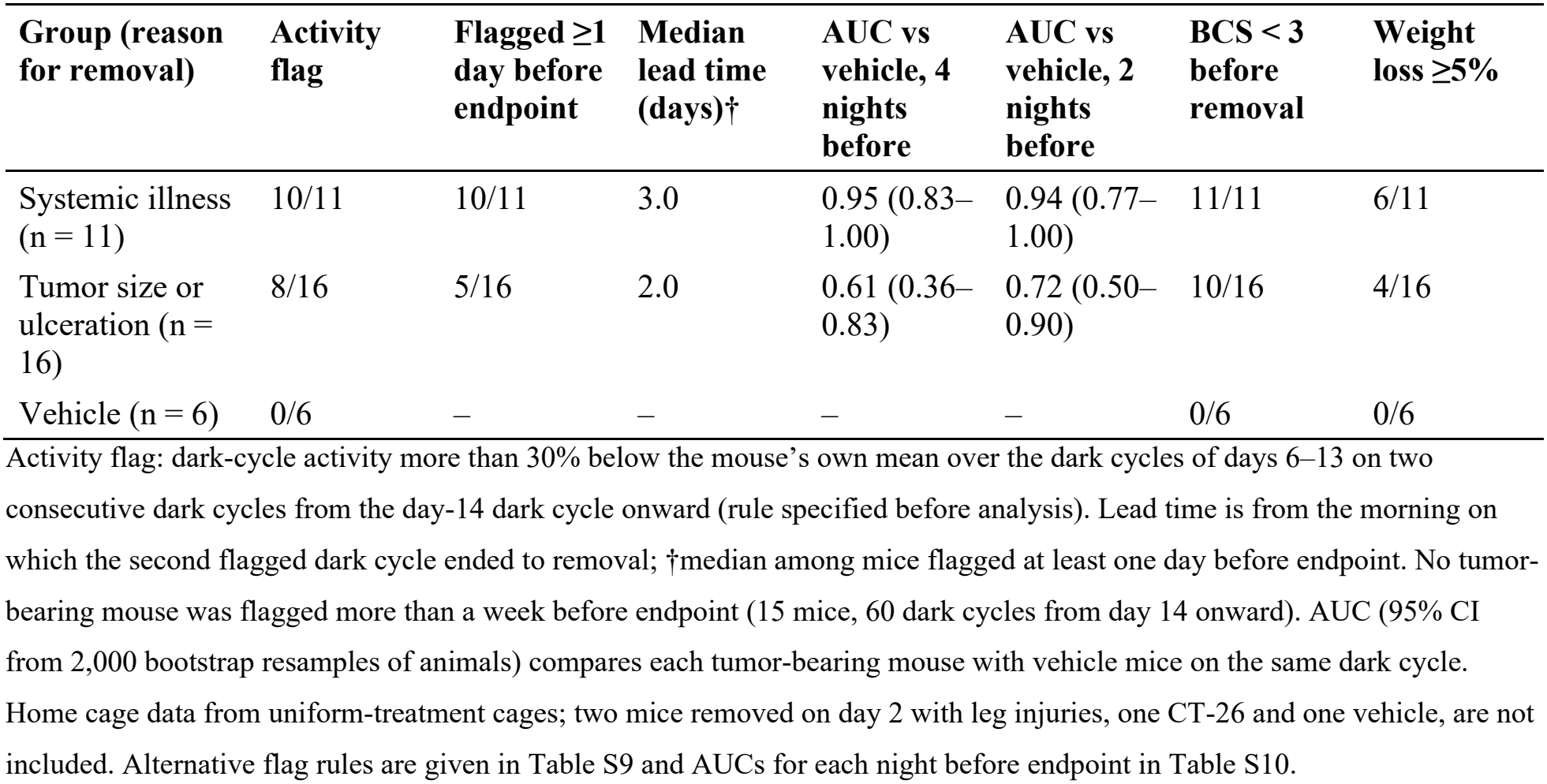
Detection of individual tumor-bearing mice before humane endpoint in the cachexia model.

| **Group (reason for removal)** | **Activity flag** | **Flagged ≥1 day before endpoint** | **Median lead time (days)†** | **AUC vs vehicle, 4 nights before** | **AUC vs vehicle, 2 nights before** | **BCS < 3 before removal** | **Weight loss ≥5%** |
|---|---|---|---|---|---|---|---|
| Systemic illness (n = 11) | 10/11 | 10/11 | 3.0 | 0.95 (0.83–1.00) | 0.94 (0.77–1.00) | 11/11 | 6/11 |
| Tumor size or ulceration (n = 16) | 8/16 | 5/16 | 2.0 | 0.61 (0.36–0.83) | 0.72 (0.50–0.90) | 10/16 | 4/16 |
| Vehicle (n = 6) | 0/6 | – | – | – | – | 0/6 | 0/6 |

Activity flag: dark-cycle activity more than 30% below the mouse’s own mean over the dark cycles of days 6–13 on two consecutive dark cycles from the day-14 dark cycle onward (rule specified before analysis). Lead time is from the morning on which the second flagged dark cycle ended to removal; †median among mice flagged at least one day before endpoint. No tumor-bearing mouse was flagged more than a week before endpoint (15 mice, 60 dark cycles from day 14 onward). AUC (95% CI from 2,000 bootstrap resamples of animals) compares each tumor-bearing mouse with vehicle mice on the same dark cycle. Home cage data from uniform-treatment cages; two mice removed on day 2 with leg injuries, one CT-26 and one vehicle, are not included. Alternative flag rules are given in Table S9 and AUCs for each night before endpoint in Table S10.

**Table 3.**
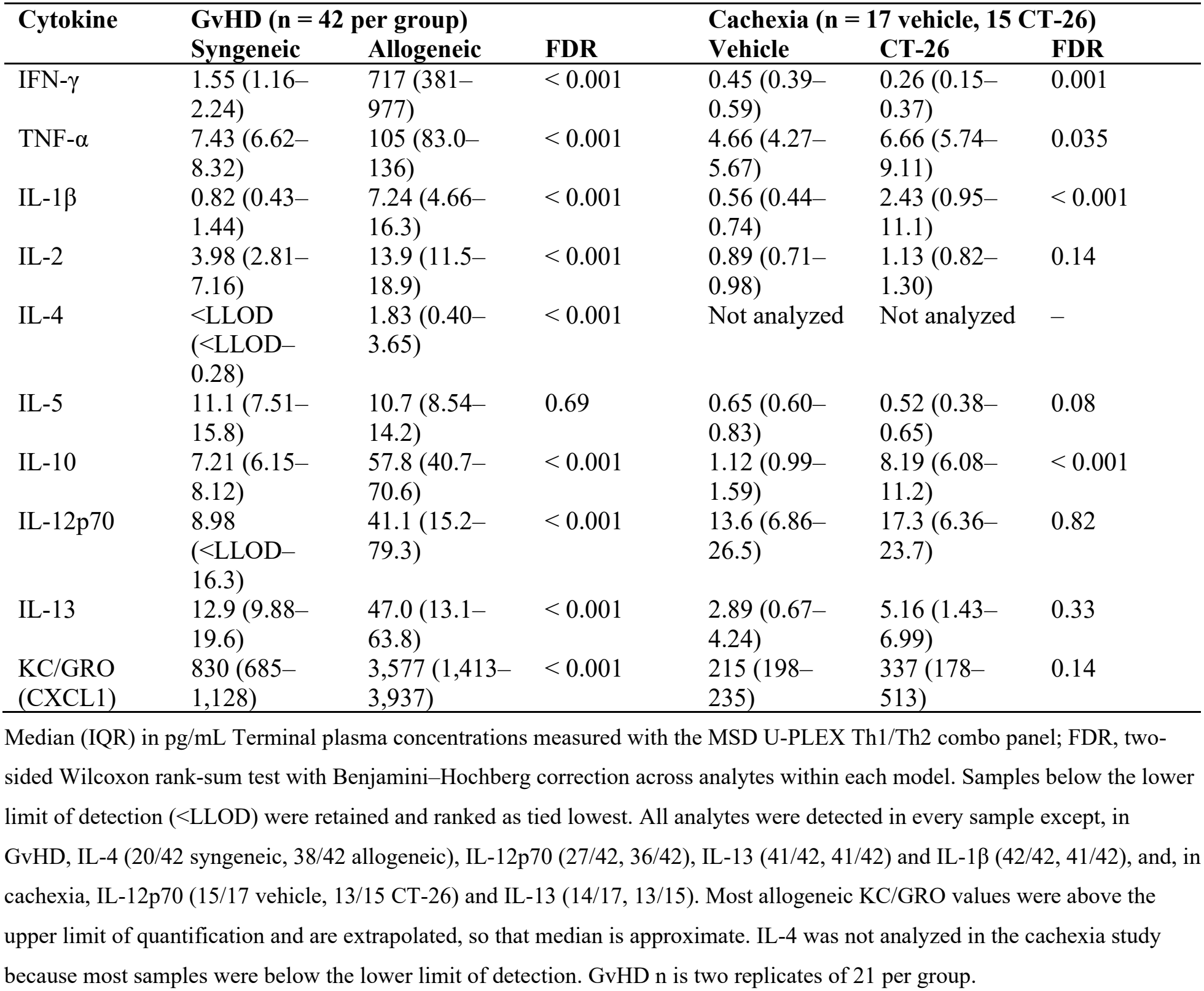
Terminal plasma cytokines in the GvHD and cachexia models.

| **Cytokine** | **GvHD (n = 42 per group)** |  |  | **Cachexia (n = 17 vehicle, 15 CT-26)** |  |  |
|  | **Syngeneic** | **Allogeneic** | **FDR** | **Vehicle** | **CT-26** | **FDR** |
|---|---|---|---|---|---|---|
| IFN-γ | 1.55 (1.16–2.24) | 717 (381–977) | < 0.001 | 0.45 (0.39–0.59) | 0.26 (0.15–0.37) | 0.001 |
| TNF-α | 7.43 (6.62–8.32) | 105 (83.0–136) | < 0.001 | 4.66 (4.27–5.67) | 6.66 (5.74–9.11) | 0.035 |
| IL-1β | 0.82 (0.43–1.44) | 7.24 (4.66–16.3) | < 0.001 | 0.56 (0.44–0.74) | 2.43 (0.95–11.1) | < 0.001 |
| IL-2 | 3.98 (2.81–7.16) | 13.9 (11.5–18.9) | < 0.001 | 0.89 (0.71–0.98) | 1.13 (0.82–1.30) | 0.14 |
| IL-4 | <LLOD (<LLOD–0.28) | 1.83 (0.40–3.65) | < 0.001 | Not analyzed | Not analyzed | – |
| IL-5 | 11.1 (7.51–15.8) | 10.7 (8.54–14.2) | 0.69 | 0.65 (0.60–0.83) | 0.52 (0.38–0.65) | 0.08 |
| IL-10 | 7.21 (6.15–8.12) | 57.8 (40.7–70.6) | < 0.001 | 1.12 (0.99–1.59) | 8.19 (6.08–11.2) | < 0.001 |
| IL-12p70 | 8.98 (<LLOD–16.3) | 41.1 (15.2–79.3) | < 0.001 | 13.6 (6.86–26.5) | 17.3 (6.36–23.7) | 0.82 |
| IL-13 | 12.9 (9.88–19.6) | 47.0 (13.1–63.8) | < 0.001 | 2.89 (0.67–4.24) | 5.16 (1.43–6.99) | 0.33 |
| KC/GRO (CXCL1) | 830 (685–1,128) | 3,577 (1,413–3,937) | < 0.001 | 215 (198–235) | 337 (178–513) | 0.14 |

Median (IQR) in pg/mL Terminal plasma concentrations measured with the MSD U-PLEX Th1/Th2 combo panel; FDR, two-sided Wilcoxon rank-sum test with Benjamini–Hochberg correction across analytes within each model. Samples below the lower limit of detection (<LLOD) were retained and ranked as tied lowest. All analytes were detected in every sample except, in GvHD, IL-4 (20/42 syngeneic, 38/42 allogeneic), IL-12p70 (27/42, 36/42), IL-13 (41/42, 41/42) and IL-1β (42/42, 41/42), and, in cachexia, IL-12p70 (15/17 vehicle, 13/15 CT-26) and IL-13 (14/17, 13/15). Most allogeneic KC/GRO values were above the upper limit of quantification and are extrapolated, so that median is approximate. IL-4 was not analyzed in the cachexia study because most samples were below the lower limit of detection. GvHD n is two replicates of 21 per group.

### Home cage measures reflect immune-mediated disease biology in GvHD

To establish biological alignment, we evaluated home cage measures in a well-characterized allogeneic GvHD model in which immune activation is independently confirmed by terminal cytokine profiling, and in which body weight and body condition scoring provide conventional clinical anchors. Female BALB/cJ recipient mice received either allogeneic (C57BL/6J-derived) or syngeneic (BALB/cJ-derived) immune cell transfers following lethal irradiation. Mice were monitored continuously in their home cages from the day of transfer in two independent replicates of 21 mice per group. Allogeneic recipients in replicate 2 were euthanized on the afternoon of day 5, so the day-5 dark cycle is from replicate 1 allogeneic recipients only, and their day-5 light cycle ends at removal.

Activity diverged between allogeneic and syngeneic recipients over the course of the study (Fig. 1A,B). Both groups showed a similar decline in activity over the first two days after transfer and did not differ in the dark cycle through day 2. Differences were largest in the dark (active) cycle: from day 3 onward, dark-cycle activity in allogeneic recipients was significantly lower than in syngeneic controls on every remaining dark cycle (days 3, 4 and 5; all FDR < 0.001), with a significant main effect of treatment (F(1, 25.2) = 67.51, FDR < 0.001) and a significant treatment x time interaction (F(5, 389.8) = 98.98, FDR < 0.001; Tables S1 and S2). Smaller differences were present in the light cycle on days 3 and 4, where the treatment x time interaction was also significant (F(5, 409.4) = 9.74, FDR < 0.001) but there was no main effect of treatment (F(1,25.0) = 0.03, FDR = 0.93). A 24-h moving average of the same data makes the trend easier to see (Fig. 1B). Activity in allogeneic recipients was similar to syngeneic controls on day 3, fell to roughly half by day 4, and remained between 40% and 50% through the end of day 5.

Other home cage measures showed coordinated but distinct changes (Fig. 1A,B). Respiratory rate showed only small and inconsistent group differences: it was lower in allogeneic recipients during the day-4 light cycle (−10 breaths min⁻¹, FDR < 0.01) and higher during the day-5 light cycle (+13 breaths min⁻¹, FDR < 0.001), with no significant main effect of treatment in either cycle (dark cycle F(1, 25.9) = 0.02, FDR = 0.93; light cycle F(1, 25.0) = 0.14, FDR = 0.85). The significant treatment × time interaction in both cycles (light F(5, 464.1) = 8.53, FDR < 0.001; dark F(5, 432.5) = 3.07, FDR = 0.011) therefore reflected day-to-day reversals in sign rather than a consistent shift: the two-light-cycle differences above, and a similar but non-significant pattern in the dark cycle (−10 and +11 breaths min^-1^ on days 3 and 5; FDR ≥ 0.08). Dark-cycle feeding was significantly reduced in allogeneic recipients on the same nights as activity (days 3–5; all FDR < 0.001; treatment x time, dark cycle F(5, 390.1) = 40.69, FDR < 0.001; light cycle F(5, 409.4) = 2.90, FDR = 0.014), and the reduction grew from day 3 to day 5.

Conventional clinical endpoints followed a similar course (Fig. 1C,D). Body weight fell by 9-10% in both groups by days 2-3 after irradiation, then diverged; syngeneic recipients regained baseline weight by day 6, whereas allogeneic recipients lost 18% of baseline by day 5 and 22% by day 6. Between-group differences were significant from day 4 onward (6.0, 13.1 and 23.2 percentage points on days 4, 5 and 6; all p < 0.001) and absent on days 0-1 (Fig. 1C and Table S3). Body condition score (BCS) in allogeneic recipients was lower than in syngeneic controls from day 3 onward. The day3 difference was small (0.07 points, p = 0.019), widening to 0.20 points on day 4, 0.35 on day 5 and 1.05 on day 6 (all p < 0.001; Fig. 1D), when allogeneic BCS averaged 1.9. Syngeneic controls showed a transient dip (mean 2.6 on day 5) before returning to 2.9 by day 6. Day-6 values for allogeneic recipients are from replicate 1 only (n = 21), as replicate 2 allogeneic recipients were euthanized on day 5. Activity and feeding therefore diverged on day 3, the same day as the first change in group-mean BCS, and a day before body weight. Based on the effect sizes observed, detecting the observed differences with 80% power (two-sided α = 0.05) would require 3–4 mice per group for activity in the day 3 dark cycle, compared with 9–62 for feeding in the same dark cycle, 8–10 for body weight and 8–13 for body condition score on day 4 (ranges across the two replicates). Feeding became a substantially stronger discriminator one night later, requiring 4–7 mice per group in the day 4 dark cycle. Cytokine profiling at terminal assessment confirmed immune activation in allogeneic recipients. Nine of the ten cytokines measured (IFN-γ, TNF-α, IL-1β, IL-2, IL-4, IL-10, IL-12p70, IL-13, and KC/GRO) were significantly higher in allogeneic recipients than in syngeneic controls (Wilcoxon rank-sum, all FDR < 0.001; n = 42 per group; Table 3, Table S4). Only IL-5 did not differ between groups (FDR = 0.69). The largest differences were in IFN-γ, elevated by more than two orders of magnitude, and TNF-α, elevated more than tenfold. Most allogeneic KC/GRO values exceeded the upper limit of quantification and were extrapolated, so differences are approximate.

To test whether group differences across all measures held in individual animals, we calculated, for each study day, the area under the receiver operating characteristic curve (AUC) for discriminating allogeneic from syngeneic recipients in each replicate (n = 21 per group per replicate). Of the measures tested, dark-cycle activity discriminated earliest and most consistently. Day 2 dark cycle activity did not discriminate the groups in either replicate (AUC 0.49–0.59), but in the day-3 dark cycle, which ended on the morning of day 4, activity separated the groups almost completely in both replicates (AUC 0.99 and 1.00). Body weight and body condition score recorded the same morning separated the groups only partly (AUC 0.78–0.86; Table 1). Other measures reached comparable discrimination later: feeding in the day-4 dark cycle (AUC 0.93) and body weight on day 5 (both replicates, AUC 0.98). Light-cycle activity discriminated less consistently (day-4 AUC 0.87 and 0.62 in replicates 1 and 2; values for all measures are given in Table S5).

The AUC describes separation within an experiment, but not whether a single cut-off would hold in another. We therefore selected a day-3 dark-cycle activity threshold in replicate 1 (≤0.28 cm s⁻¹) and applied unchanged to replicate 2. It correctly classified 19 of 21 allogeneic recipients (sensitivity 90%, 95% CI 70–99%) and 21 of 21 syngeneic recipients (specificity 100%, 95% CI 84–100%); leave-one-cage-out cross-validation within replicate 1 gave similar results for activity (Table S6). Thresholds for body weight and body condition score selected the same way misclassified 10 and 15 of 21 syngeneic recipients, respectively; these measures overlapped substantially between groups in both replicates, and values in syngeneic controls also shifted between replicates (Table 1).

### A coordinated multi-system home cage response reflects systemic disease in cancer cachexia

To establish system-level integration, we evaluated home cage measures in a subcutaneous CT-26 tumor engraftment model of cancer cachexia in male CD2F1 mice, in which tumor growth is accompanied by coordinated behavioral, metabolic and physiological disruption (Baracos et al., 2018). Tumor-bearing mice were grouped in two ways, one to support group-level time series analysis and a second to support individual-level analyses. For the group-level time series analyses, mice were grouped by when they reached humane endpoint. Mice were lost progressively throughout the second half of the study, reaching humane endpoints between days 19 and 30. Pooling all tumor-bearing mice would therefore have compared an increasingly small and selective subset of mice with earlier timepoints. Mice were therefore categorized as early endpoint (removed by study day 21) and late endpoint (removed after day 21), so that mice within each group progressed on a similar timescale. For the individual-level analysis, the same mice were grouped instead by the recorded reason for removal, systemic illness (low body condition, sickness, lethargy, or found dead) or local tumor criteria (tumor volume ≥ 1,500 mm^3^ or ulceration). CT-26 tumors can reach size or ulceration limits before systemic disease develops, so mice removed on local criteria would not be expected to mount as pronounced a systemic response as those removed for cachexia and related signs. Comparing the two separates the home cage signal attributable to systemic illness from that attributable to tumor presence alone. Both analyses used the 27 tumor-bearing mice housed in uniform-treatment cages. The two classifications cross-cut: of the 12 early-endpoint mice, 3 were removed for systemic illness and 9 for local tumor criteria, whereas of the 15 late-endpoint mice, 8 were removed for systemic illness and 7 for local tumor criteria.

At the group level, home cage measures from several functional domains changed during tumor progression, each with distinct timing (Fig. 2A–C; raw hourly traces in Fig. S1). Dark-cycle huddling increased in both early and late-endpoint groups on days 2 through 7 and then returned to control levels. Huddling rose again on days 19 and 20 in the early-endpoint group and from day 20 through 27 in the late-endpoint group (by 14–50 percentage points; FDR < 0.05 to < 0.001; treatment × time F(47, 692.9) = 6.16, FDR < 0.001; Fig. 2A, Table S7). Dark-cycle activity was transiently reduced in the early-endpoint group on day 2 only, and no dark cycle activity after the first week differed significantly from vehicle controls in that group. In the late-endpoint group, dark-cycle activity was significantly reduced on every dark cycle from day 21 to day 27 except day 23 (FDR = 0.058), and the reduction deepened progressively (treatment × time F(47, 702.2) = 10.33, FDR < 0.001, Fig. 2B). Resting respiratory rate rose later, by 25–36 breaths min⁻¹ in the light cycles of days 24–27 and in the dark cycle of day 26 (FDR < 0.01 to < 0.001; treatment × time, light cycle F(49, 723.2) = 3.42, FDR < 0.001, Fig. 2C).

Tumor growth and survival, analyzed in all tumor-bearing and vehicle mice rather than only those in uniform-treatment cages, provided independent anchors for disease severity (Fig. S2A,B). Tumor volume increased progressively in both early- and late-endpoint groups and differed significantly from vehicle controls from day 12 onward (FDR < 0.01 to < 0.001) as well as transiently on day 7 in the early-endpoint group (FDR < 0.05). Tumor volume exceeded 1,000 mm³ by day 21 in the early-endpoint group and by day 23 in the late-endpoint group, reaching 1,538 ± 95 mm³ in the late-endpoint group by day 28 (Table S8). On day 19, the last day on which all early-endpoint mice contributed, tumors were larger in the early-endpoint group than the late-endpoint group (977 ± 86 vs 750 ± 81 mm³). Survival of CT-26-engrafted mice declined from day 19 onward, to 8% remaining after day 28, whereas all vehicle controls survived (log-rank test, χ²(1) = 41.69, p < 0.001).

Terminal cytokine profiling showed systemic immune alteration in tumor-bearing mice (Table 3; n = 15 CT-26 and 17 vehicle mice). Of the nine analytes analyzed, IL-10 and IL-1β were significantly higher than in vehicle controls (both FDR < 0.001) and TNF-α modestly higher (FDR = 0.035), whereas IFN-γ was lower (FDR = 0.001). IL-2, IL-5, IL-12p70, IL-13 and KC/GRO did not differ after FDR correction. This comparison pools all tumor-bearing mice rather than splitting by endpoint because plasma was available from only 4 of the 15 early-endpoint mice.

Next, we tested whether a decline in activity identified individual animals ahead of humane endpoints. A decline was flagged when dark-cycle activity fell more than 30% below the mouse’s own mean over the dark cycles of days 6–13 on two consecutive dark cycles, a rule specified before analysis. The flag identified 10 of 11 mice removed for systemic illness, all at least one day before endpoint (median lead time 3 days), and 8 of 16 removed for local tumor criteria (Table 2). No vehicle mouse (n = 6) met the criterion, although 8 of 96 vehicle mouse-nights showed isolated single-night dips. No tumor-bearing mouse was flagged more than a week before its endpoint (60 mouse-nights in 15 mice). The one unflagged systemic-illness mouse showed declines in body condition score (to 2.75) and body weight (> 5% below baseline) on day 16, three days before it reached humane endpoint and was removed on day 19. The result held across alternative thresholds (20–40%) and consecutive dark cycles (two or three), 8 to 11 of the 11 systemic-illness mice and no vehicle mice were flagged (Table S9).

Aligned to each mouse’s endpoint, dark-cycle activity discriminated systemic-illness mice from vehicle mice beginning four nights before endpoint (AUC 0.94–1.00), whereas AUC for mice removed for local tumor criteria remained between 0.49 and 0.72 until the last dark cycle before removal (Table S10). Conventional measures recorded in the same mice behaved differently.

Body weight loss of at least 5% identified only 6 of 11 systemic-illness mice, 4 of 16 mice removed for local tumor criteria, and in no vehicle mice. Body condition score is itself part of the systemic illness criterion, so its fall below 3 in all 11 of those mice is expected; the informative comparison is that it also fell below 3 in 10 of the 16 mice removed for local tumor criteria, and so did not distinguish systemic illness from local tumor burden. Among flagged systemic-illness mice whose score fell below 3, it did so before the activity flag in 4, on the same day in 2, and after the flag in 4; among flagged local criteria mice it fell first in 5 of 6.

Because tumor burden itself reduces activity, we asked whether the activity decline in each mouse exceeded what its own tumor volume predicted. Across 595 dark cycles from 27 tumor-bearing mice, relative activity fell with tumor volume in both groups, but approximately twice as steeply in mice that went on to a systemic illness endpoint than in those removed for local tumor criteria (−4.5% versus −2.4% of baseline per 100 mm³; interaction p < 0.001; Fig. 2D). When tumor volume and proximity to endpoint were entered in the same model, both remained significant: relative activity fell by 2.0% of baseline per 100 mm^3^ of tumor (p < 0.001) and by a further 0.8% for each night closer to removal (p = 0.002). After removing the component predicted by tumor volume, residual activity in mice approaching a systemic illness endpoint fell progressively from approximately five dark cycles before removal, reaching 35–40% below prediction on the final two nights, whereas mice removed for local tumor criteria remained at the predicted level throughout (Fig. 2E).

### Home cage measures detect a dose-dependent systemic inflammatory response to LPS

To establish responsiveness to perturbation, we conducted a five-group LPS dose-response study in C57BL/6J mice (vehicle, 0.3, 0.5, 1.0, and 2.0 mg/kg IP; 9 mice per dose group across 3 cages; 14 vehicle mice across 5 cages). LPS suppressed home cage activity at every dose tested (Fig. 3A). Activity was significantly lower than vehicle in the light cycle of the injection day and in the first post-injection dark cycle, approximately 7–21 h after dosing (all doses FDR < 0.001). The duration of suppression increased with dose. At 0.3 mg/kg activity remained suppressed through the day-0 dark cycle; at 0.5 mg/kg through day-1 light cycle; at 1.0 mg/kg through day-1 dark cycle; and at 2.0 mg/kg through day 2, in both light and dark cycles (treatment × time, dark cycle F(24, 265.4) = 10.08, FDR < 0.001; light cycle F(28, 310.6) = 11.87, FDR < 0.001; Table S11). After day 2, differences from vehicle were no longer consistently significant at any dose; isolated differences in the day-4 light cycle were present at all doses and did not follow the dose ordering.

In individual mice, both the depth and the duration of suppression tracked dose. Relative to each mouse’s own pre-dose level, median suppression in the first post-injection dark cycle deepened from 82% at 0.3 mg/kg to 95% at 2.0 mg/kg (Spearman ρ = 0.74). Recovery to 80% of the pre-dose level took a median of 3 nights at 0.3–1.0 mg/kg. At 2.0 mg/kg it took a median 4 nights among mice that recovered. However, 3 of the 8 mice followed for seven nights did not recover (Table S12).

Respiratory rate followed a different pattern (Fig. 3B). No dose changed respiratory rate during the first post-injection dark cycle, when activity suppression was greatest. At 2.0 mg/kg only, respiratory rate rose sharply in the following light cycle (day 1; +52 breaths min⁻¹ vs vehicle, FDR < 0.001) and then returned to vehicle levels. No lower dose differed significantly from vehicle at any timepoint. Treatment × time interactions were significant in both cycles (dark cycle F(24, 261.0) = 2.22, FDR = 0.001; light cycle F(28, 309.5) = 5.96, FDR < 0.001), The respiratory response therefore required a higher dose and followed different timing than activity suppression.

Time spent feeding was reduced at every dose in the first post-injection dark cycle, with the size of the reduction increasing with dose (5.4 to 9.4 percentage points below vehicle). Feeding began to increase again from day 1 at every dose: by the light cycle of day 1 it had returned to vehicle levels at 0.3 and 0.5 mg/kg and exceeded them at 1.0 mg/kg, whereas at 2.0 mg/kg feeding recovered partly from its low point in the first post-injection dark cycle but remained significantly below vehicle through the day-1 light and dark cycles (Fig. 3C; treatment × time, dark cycle F(24, 265.7) = 14.86, FDR < 0.001; light cycle F(28, 310.3) = 9.83, FDR < 0.001). Feeding later rose above vehicle levels: in the light cycle from day 3 at 2.0 mg/kg, and in the dark cycle from day 4 at 0.3, 1.0 and 2.0 mg/kg though not at 0.5 mg/kg. This compensatory increase of 2–8 percentage points recurred through day 5 or 6.

Body weight tracked the acute phase of this response (Fig. 3D; treatment, time, and treatment × time all p < 0.0001; Table S13). All doses reduced body weight relative to vehicle on days 1–3 (all p ≤ 0.002). At 0.3–1.0 mg/kg, weight was lowest on day 1 (approximately 9–10% below baseline) and had returned to baseline by day 7; at 2.0 mg/kg, weight continued to fall to approximately 15% below baseline on day 2 and remained about 6% below baseline on day 7. Because vehicle-treated mice gained approximately 3-4% over the same period, body weight on day 7 remained significantly lower than vehicle at 2.0 mg/kg (p < 0.0001) and at 0.3 mg/kg (p = 0.0056), but not at 0.5 or 1.0 mg/kg.

### Additional home cage measures corroborate the primary findings

The nine home cage measures not shown in the figures were consistent with the four presented (Table S1; bin-level results in Tables S2, S7 and S11). In all three models, time spent active, locomoting and climbing, and distance travelled, decreased in the same dark-cycle bins as activity, and time spent inactive increased correspondingly. Huddling, shown for the cachexia model in Fig. 2A, also increased in allogeneic GvHD recipients and after LPS, and social distance decreased (cage-mates were closer together) in both. Social distance did not differ in the cachexia model. Time spent drinking decreased, mainly in the dark cycle, in the GvHD and LPS models, but not in the cachexia model. Inferred sleep increased during the dark cycle at every LPS dose, and in tumor-bearing mice during the first week and again before endpoint. In allogeneic GvHD recipients it rose 22 percentage points above syngeneic controls in the day-3 dark cycle and then fell 7 points below them in the day-4 dark cycle. Time undetected increased by 14–30 percentage points in late-endpoint cachexia mice from day 25 and was slightly lower in allogeneic GvHD recipients on days 4–5

## DISCUSSION

This study tested whether home cage measures are clinically valid for detecting, characterizing and interpreting systemic inflammatory and immune responses in preclinical mouse models.

Each of three models addressed one dimension of clinical validity: biological alignment in GvHD, system-level integration in cachexia, and responsiveness to perturbation after LPS. Across the three models, home cage measures changed on distinct timescales that once-daily endpoints cannot resolve, and in GvHD and cachexia, those changes distinguished affected from control animals at the level of individual mice, not only group means (Tables 1 and 2). Together, these results show that home cage measures are biologically interpretable read-outs of systemic inflammatory and immune state rather than statistical correlates of experimental condition.

In GvHD, home cage changes aligned with independently confirmed disease: IFN-γ, TNF-α, IL-1β and six other cytokines were elevated at terminal assessment in allogeneic recipients, matching the established cytokine-driven pathophysiology of acute GvHD (Ferrara et al., 2009; Markey et al., 2014). The shared decline in activity and feeding in both groups over the first two days, with a parallel 9–10% loss of body weight by days 2–3 (Fig. 1C), is consistent with the common effects of lethal irradiation and cell transfer rather than allogeneic disease. Group-level validity is not sufficient for clinical validation. Body weight and body condition discriminated only moderately in either replicate (AUC 0.78–0.86) because the groups overlapped substantially, and cutoffs transferred unchanged to the second replicate misclassified 10 of 21 syngeneic controls for body weight and 15 of 21 for body condition (Table 1). In contrast, dark-cycle activity on day 3 (AUC 0.99 and 1.00 in two replicates) separated individual allogeneic from syngeneic recipients more completely than body weight or body condition score, and a threshold set in one replicate transferred unchanged to the second, correctly assigning 21 of 21 syngeneic controls and 19 of 21 allogeneic recipients (Table 1). This supports the use of activity as a reproducible classification rule under the conditions tested, though the threshold has not been tested against individual welfare or disease-severity outcomes and is not yet a criterion for humane intervention.

In cachexia, home cage measures reflected coordinated engagement of multiple physiological systems rather than isolated change in a single parameter. As in GvHD, terminal cytokines provide a comparable molecular anchor: elevated IL-1β and TNF-α are consistent with the pro-inflammatory, catabolic signaling implicated in cachexia (Baracos et al., 2018), and elevated IL-10 with reduced IFN-γ indicates a shift toward an immunoregulatory profile. Huddling rose from day 20, dark-cycle activity fell from day 21, and resting respiratory rate rose from day 24.

Because huddling is scored only while a mouse is inactive, part of its increase is expected to follow from reduced activity. Huddling rose a day before activity fell and rose in the early-endpoint group without a significant late change in activity, indicating it is not simply a by-product of inactivity (Fig. 2A,B). Respiratory rate is measured at rest, so its changes cannot be explained by movement at all; the cause of the increase was not determined. The three domains therefore changed in a fixed order on distinct timescales, which is the pattern this dimension predicts. Group means were least informative in the early-endpoint group, where only huddling changed significantly (Fig. 2). Nine of those 12 mice were removed on local tumor criteria rather than for systemic illness, and in individual animals activity relative to tumor volume fell roughly half as steeply in local-criteria mice as in those reaching a systemic illness endpoint (Fig. 2D,E), so the weak group-level signal reflects group composition rather than insensitivity of the measures.

After LPS, home cage measures changed in proportion to the strength of the perturbation. Activity suppression deepened and lasted longer with increasing LPS dose, and in individual mice both the depth of suppression and the time to recovery tracked dose directly (Fig. 3A; Table S12). Respiratory rate dissociated from this pattern: it rose only at the highest dose and only after the acute dark-cycle suppression of activity had passed (Fig. 3B; Tables S11 and S13). Respiratory involvement therefore captures a physiologically distinct aspect of systemic inflammation that activity alone would not reveal, mirroring its clinical role as a strong predictor of serious deterioration that is nonetheless under-recorded (Cretikos et al., 2008).

The changes seen across all three models can be explained by established disease biology. Pro-inflammatory cytokines, including IL-1β, TNF-α and IL-6, signal to the brain through humoral, neural and cellular routes to produce the conserved sickness behavior syndrome of reduced activity and feeding, altered sleep and reduced social exploration (Hart, 1988; Kelley et al., 2003; Dantzer and Kelley, 2007). Of these, IL-1β and TNF-α were elevated both in allogeneic GvHD recipients and in tumor-bearing mice here (Table 3). Social behavior changed in a less expected direction: in GvHD and after LPS, sickness was accompanied by more huddling and shorter distances between cage-mates rather than the reduced social exploration usually used to define social withdrawal (Table S1). Because standard housing temperatures sit below the thermoneutral zone of mice and huddling reduces heat loss, this increased contact may serve thermoregulation in animals generating less heat due to reduced activity (Landen et al., 2024); without body temperature measurements, thermoregulatory and social motives cannot be distinguished here. Respiratory rate changed late and only in more severely affected animals, suggesting engagement of cardiorespiratory regulation at higher levels of systemic inflammation rather than with the acute sickness response.

No single model establishes clinical validity on its own. GvHD is driven by allogeneic T cell activation, cachexia by tumor-mediated metabolic and inflammatory disruption, and LPS-induced inflammation by innate pattern recognition receptor activation. These mechanisms share systemic cytokine elevation but differ in temporal dynamics, cellular mediators and organ involvement, so the coherent response of home cage measures across all three indicates that the validation is not specific to a single mechanism and may extend to other inflammatory contexts, including autoimmune, infection and neuroinflammation models and immunotoxicity studies.

Intermittent endpoints leave open when a response begins, how it progresses, which physiological systems it engages, and when it resolves. Continuous recording answered each, and showed what a conventional design would have missed or misread. In GvHD, the changes were largest in the dark cycle, which routine daytime checks do not sample (Fig. 1A,B); dark-cycle effects missed by daytime observation have also been reported after LPS (Ahloy-Dallaire et al., 2019; Hasriadi et al., 2021) and chemotherapy (Terry et al., 2023). In the LPS model, a single post-dose timepoint would have understated the differences between doses, and intermittent body weight compresses the post-acute rebound in feeding into a single net value (Fig. 3A,C; Table S13). In cachexia, group-level activity declined from the day-21 dark cycle, a day before the first late-endpoint removals, whereas in individual mice the same decline flagged animals a median of three days before their own endpoints (Fig. 2B; Table 2): because animals reach endpoints at different times, averaging across them dilutes declines that are clear in each animal’s own record.

Clinical validation establishes that measures are biologically interpretable; it does not by itself demonstrate improved decision-making, which requires separate prospective assessment. The findings nonetheless identify several candidate applications. A sustained decline in dark-cycle activity, which flagged mice developing systemic illness ahead of their own endpoints with no false alarms among the six vehicle mice in cachexia (Table 2), is a candidate early-warning criterion for increased monitoring, though its predictive value needs testing prospectively and against larger control groups. Conventional indicators were less suited to this purpose in cachexia: body weight was insensitive because tumor mass offsets tissue loss, and body condition score fell before the activity flag in some systemic-illness mice and after it in others, and also fell in most mice removed on local tumor criteria. The activity flag was itself raised in half of those mice; whether these are false alarms or systemic disease developing before the local criterion was met cannot be determined here. The ordered sequence observed in cachexia offers a way to stage disease and to time interventions by trajectory rather than by calendar. In the LPS model, 0.3 mg/kg produced significant suppression that was shallower and resolved sooner than at 2.0 mg/kg, so lower challenge doses may suffice where an acute inflammatory read-out is the aim, whereas respiratory engagement and weight loss persisting at day 7 required 2.0 mg/kg; home cage activity has similarly been used to track recovery after LPS and influenza infection (Vagima et al., 2020). The measures were not interchangeable: activity changed in all three models, feeding tracked acute and immune-mediated disease, and respiratory rate marked more severe or advanced states (Table S1). Whether home cage measures could replace body weight and body condition scoring rather than complement them remains to be tested.

These applications advance two of the 3Rs (Russell and Burch, 1959). Refinement follows from the early-warning potential, from lower challenge doses, and from remote observation that reduces handling and disturbance, and with it the measurement artifacts that intervention introduces (Coravos et al., 2020). Reduction follows from the information each animal provides: continuous, time-stamped recording captured onset and progression—and, where the challenge was survivable, recovery—across multiple behavioral and physiological measures in the same animals, rather than requiring separate cohorts or interim sampling to resolve timing. It also gave a more sensitive endpoint—detecting the day-3 difference in dark-cycle activity in GvHD required roughly a third to half as many mice per group as body weight or body condition score. The aim is not simply more data per animal, but data that inform decisions: when to intervene, which dose to use, and how many animals are needed.

The study has several caveats. Mice were socially housed, generally three per cage, in line with welfare guidelines (National Research Council, 2011; Directive 2010/63/EU, 2010), which also allows social behavior to be measured. Because cage-mates share an environment and influence one another’s behavior, measurements from the same cage are not fully independent, and in GvHD and cachexia sick animals may have altered the behavior of healthier cage-mates and vice versa. We addressed this with random effects for cage and for animal within cage, and in cachexia by excluding mixed-treatment cages, but the number of independent cages per group was modest: the cachexia vehicle group comprised 6 mice in 2 uniform-treatment cages, which limits what the absence of false alarms in that group can establish. Cage composition also changed as animals reached humane endpoints; by day 24 half of the remaining cages held a single mouse, so huddling and social distance rest on progressively fewer animals in the final week.

Endpoint classification was retrospective and unblinded. No investigator was blinded to treatment, so clinical scoring, tumor measurement and the recorded reason for removal may have been influenced by knowledge of group assignment, although home cage data were collected automatically. Cachexia endpoint classes were assigned from free-text removal records, some of which refer to reduced movement; these record the observer’s clinical judgment rather than values read from the Envision measures, but movement assessed by eye and measured activity describe overlapping behavior. Three observations argue against that overlap explaining the result: the activity flag preceded removal by a median of three days, whereas the removal record describes the animal on its final day; body condition score, assessed by palpation, was cited in nearly every systemic illness record; and necropsy findings and terminal cytokine concentrations were consistent with systemic disease. The cachexia flag rule was itself defined before per-mouse outcomes were analyzed. A prospective study with blinded classification would be needed to establish the relationship independently.

Biological confirmation was limited. Cytokines were measured only at terminal assessment, so they confirm that home cage changes occurred in animals with systemic immune activation but not how the two relate over time; in individual animals this was examined only as an exploratory analysis in 14 tumor-bearing mice, in which no cytokine-home cage correlation survived correction for multiple testing (Table S14). In cachexia the cytokine comparison mainly reflects late-endpoint mice, and the panel, set by the established protocol, omitted IL-6, a principal mediator of cachexia in murine colon carcinoma models (Strassmann et al., 1992). Cytokines were not measured in the LPS study, and systemic inflammation was not assessed by histopathology or organ weights in any model. Time undetected increased in late-endpoint cachexia mice from day 25, and because no measures are recorded while an animal is undetected, values for the sickest animals in that period reflect only the times they were visible; this applies to the later part of the respiratory rate increase but not to its onset on day 24 or to the onset of activity suppression on day 21.

The studies were conducted at two sites—GvHD and cachexia at The Jackson Laboratory, using established protocols that set some parameters including terminal sampling timepoints and cytokine panel, and LPS at Aptuit (Verona, Italy), with differences in husbandry such as bedding substrate—so comparisons across models reflect site and husbandry as well as disease biology. In the LPS study, 2.0 mg/kg was dosed on a different day from the lower doses, so comparisons between them span dosing days, and the second vehicle group had only one pre-dose dark cycle of recording. Some LPS effects did not follow dose order (feeding rebound, day-7 body weight and day-4 activity), possibly reflecting cage-level variation with three cages per dose group, whereas depth and duration of suppression followed dose order in individual mice (Table S12). The validation also applies only to the strains used here (C57BL/6J, BALB/cJ and CD2F1); because sickness behavior and inflammatory responsiveness differ between strains, other strains, outbred populations or species would require separate validation. Finally, because no therapeutic interventions were included, the study does not address the performance of home cage measures as treatment response biomarkers, the most direct translational application of clinical validation.

## Conclusions

Home cage measures have been shown to be sensitive to experimental manipulation, but evidence that they report identifiable and relevant biology has been lacking, making it difficult for scientists to design studies and make decisions confidently using digital measures as endpoints. Applying the In Vivo V3 framework to activity, feeding, huddling, and respiratory rate in three mechanistically distinct models of systemic inflammation, we found that these measures aligned with independently confirmed disease, engaged several physiological systems in a reproducible order, scaled with the strength of the challenge, and distinguished disease in individual animals. Because the changes can be explained by disease biology, they can be read not only as evidence that something has changed, but as evidence of what has changed and why. As validation evidence accumulates across disease contexts, standardized home cage endpoint libraries, analogous to validated clinical biomarker panels, become feasible.

For investigators, the implications are concrete: examine dark-cycle data separately, time sampling and interventions to the home cage signal rather than the calendar, select challenge doses and endpoints by the duration and breadth of the response, and choose measures according to disease context. The next step is to show that these measures improve decisions, by testing them prospectively as triggers for subject stratification, humane endpoints, treatment timing and dose selection: the evidence needed for better science and for more judicious use of animals.

## MATERIALS AND METHODS

### Animals

Three independent cohorts of mice (*Mus musculus* Linnaeus 1758) were used, one for each experimental model. All mice were obtained from The Jackson Laboratory (Bar Harbor, ME). For the GvHD model, female BALB/cJ mice served as recipients (JAX stock #000651, 8–12 weeks of age) and female C57BL/6J mice served as donors. Female mice were selected for the GvHD model to avoid conspecific aggression arising from allogeneic immune activation. For the cachexia model, male CD2F1 mice (F1 progeny of BALB/cJ females × DBA/2J males, 8–12 weeks of age) were used. Male mice were selected for the cachexia model as females exhibit only mild cachectic symptoms in the CT-26 engraftment model. For the LPS dose-response model, male C57BL/6J mice (The Jackson Laboratory, Bar Harbor, ME; stock #000664; 8-12 weeks of age) were used. All mice were maintained on a 12h:12h light:dark cycle at 20–24°C, 45–65% relative humidity. Animals were socially housed (2-3 per cage) in Allentown Discovery IVC + JAX Envision™ for the duration of experiments (see below). The GvHD and cachexia cohorts were housed on a cellulose bedding while LPS cohort was housed on aspen chip. All< cohorts were provided aspen shavings for nesting. Mice had ad libitum access to standard chow and water throughout. The GvHD and cachexia studies were carried out at The Jackson Laboratory, where all procedures were approved by the Institutional Animal Care and Use Committee under AUS 15033-1. The LPS study was carried out at Aptuit (Evotec), Verona, in accordance with national legislation, under approval of the internal Aptuit Committee on Animal Research and Ethics and under authorisation issued by the Italian Ministry of Health (Authorisation Project, internal code 37005 C79); Evotec is committed to the highest standards of animal welfare and is subject to Italian Legislative Decree No. 26/2014 and European Directive No. 2010/63/EU. Animal care and housing at both sites followed the recommendations of the Association for Assessment and Accreditation of Laboratory Animal Care (AAALAC).

### Graft-versus-host disease model

The allogeneic GvHD model was established at The Jackson Laboratory (JAX XLIS) using an established protocol based on major histocompatibility complex (MHC) mismatch between donor and recipient strains, following lethal total body irradiation conditioning consistent with established murine acute GvHD models in which irradiation-induced gastrointestinal damage amplifies the systemic inflammatory cytokine response (Hill et al., 1997). C57BL/6J mice carry the H-2b haplotype and BALB/cJ mice carry the H-2d haplotype; transfer of C57BL/6J-derived immune cells into irradiated BALB/cJ recipients produces a robust allogeneic immune reaction resulting in progressive disease, whereas transfer of BALB/cJ-derived cells into BALB/cJ recipients (syngeneic control) does not.

The GvHD study was run over 2 replicates, with 21 mice per group per replicate. Recipient BALB/cJ female mice (8–12 weeks) received lethal myeloablative conditioning by total body irradiation at 600 rad (6 Gy) using an X-ray irradiator XRAD320 (Tidibado Scientific Industries), administered one day following a one-day acclimatization period. Bone marrow and splenic immune cells were harvested from 8-week-old donor BALB/cJ (syngeneic) or C57BL/6J (allogeneic) female mice on the day of irradiation according to JAX XLIS standard operating procedures. Cells were counted using a Countess automated cell counter (Thermo Fisher Scientific) prior to injection. Recipient mice received 20×10⁶ total immune cells per mouse (bone marrow and splenocytes combined) by retro-orbital injection. Following cell transfer, mice were transferred to the monitoring vivarium on the same day and digital measure collection from the home cage commenced immediately. Monitoring continued through day 6 (day 5 for replicate 2 allogeneic recipients), the period over which systemic cytokine responses are amplified by gastrointestinal tract injury in this model (Hill and Ferrara, 2000).

Body weight was recorded daily from day 0 through day 6 post-transfer (through day 5 for replicate 2 allogeneic recipients) as the primary in-life clinical anchor. Body condition score (BCS) was assessed daily using a standard 5-point scale (Ullman-Cullere and Foltz, 1999). Mice meeting humane endpoint criteria were euthanized; deceased or euthanized animals were excluded from longitudinal analyses at and beyond the date of removal. Terminal blood was collected from all mice for cytokine profiling (see below).

### Cancer cachexia model

The cancer cachexia model was established using subcutaneous engraftment of the CT-26 colorectal carcinoma cell line (BALB/c origin) in male CD2F1 mice, a model developed and validated by Drs. Steven Munger and Se-Jin Lee (The Jackson Laboratory) and shared for this study. CD2F1 males were generated in-house by mating BALB/cJ females with DBA/2J males in trios; litter sizes averaged five pups per dam. Male pups were aged to 8–12 weeks prior to engraftment and were singly housed as necessary to prevent aggression.

CT-26 cells were cultured according to JAX XLIS standard protocol. The healthiest 40 male mice received subcutaneous injection of 1×10⁶ CT-26 cells in 100 µl volume at the flank. Eighteen control mice received an equivalent volume of sterile saline. Mice were housed two or three per cage, either in uniform-treatment cages (CT-26:vehicle 3:0, 8 cages; 2:0, 2 cages; 0:3, 2 cages) or in mixed-treatment cages (2:1 and 1:2, 4 cages each). Cage-mates were littermates, except in two uniform CT-26 cages (3:0) whose mice came from different litters and were weaned together into their study cages. Mice were housed for two weeks at JAX prior to transfer to the vivarium for monitoring with Envision, during which body weight and BCS were assessed three times per week and tumor dimensions were measured by digital caliper (Grainger). Tumor volume was calculated as V= 0.5 x length x width². Upon transfer, video monitoring in the home cage commenced and body weight, BCS, and tumor measurements continued to be measured three times per week, increasing to daily as the phenotype progressed. Animals reaching humane endpoints were euthanized and removed from longitudinal analyses. Because CT-26 tumors can ulcerate, welfare cases were referred to veterinary medicine as needed. Mice were also observed daily virtually through the Envision platform to confirm that mice were moving, eating, drinking, interacting with cage-mates, and appeared well. For analysis, tumor-bearing mice were classified as early endpoint (euthanized at a humane endpoint or found dead by study day 21; n = 15) or late endpoint (all remaining tumor-bearing mice; n = 24); one mouse removed on day 2 with a leg injury was not assigned to either group. CO2 inhalation followed by cervical dislocation was used as euthanasia methods. Study days in this model are expressed relative to the start of Envision monitoring (day 0) which began 7 days after tumor engraftment. All tumor-bearing mice were euthanized at humane endpoints or at the end of the study, except one mouse found dead on day 20. All mice underwent home cage measurement. Because cage-mates influence one another’s behavior, home cage analyses included only uniform-treatment cages; mixed-treatment cages were excluded. Home cage analyses therefore included 27 CT-26 mice in 10 cages and 6 vehicle mice in 2 cages. For huddle, data were excluded for any animal-day on which that animal was the only mouse in its cage, whether it was housed alone from the start or because its cage mates had reached humane endpoints. Tumor growth and survival analyses included all 58 mice. Terminal plasma was obtained from 15 of the 40 CT-26 mice (4 early-endpoint mice removed on days 19–21 and 11 late-endpoint mice removed on days 23–30) and from 17 of the 18 vehicle mice. Sufficient plasma volume could not be obtained from the remaining tumor-bearing mice, and no plasma was collected from the two mice removed on day 2 with leg injuries. Cytokines were therefore measured in up to 15 CT-26 and 17 vehicle mice per analyte.

### LPS dose-response model

A five-group dose-response study was conducted in Aptuit, Verona, Italy in C57BL/6J mice to characterize the dose-dependence, magnitude, and temporal dynamics of the systemic inflammatory response to lipopolysaccharide (LPS) as detected by home cage measures. Mice underwent an 11-day continuous baseline home cage recording period prior to LPS administration, enabling within-subject characterization of individual baseline behavioral and physiological state.

LPS (lipopolysaccharides from *Escherichia coli* O55:B5, purified by phenol extraction; Sigma-Aldrich, St. Louis, MO; catalog #L2880, batch 223034) was dissolved in sterile saline and administered by intraperitoneal (IP) injection at doses of 0.3, 0.5, 1.0, or 2.0 mg/kg, with an injection volume of 10 mL/Kg. The vehicle control group received equivalent volumes of sterile saline by IP injection. The 2.0 mg/kg group and 3 vehicle cages were dosed on day 12 (following the 11-day baseline period) and the 0.3, 0.5, 1.0 and two vehicle cages were dosed two days later. Home cage recording continued for 12-14 days post-injection, capturing the full time course of acute response, peak effect, and recovery. Body weight was recorded on days 0-3 and 7 post-injection as a standard comparator measure of systemic effect. Statistical analyses covered the light cycle of the injection day through approximately 7 days post-injection (see Statistical analysis).

### Home cage research

Home cage behavioral and physiological data were collected using the Envision™ platform (v5.0; The Jackson Laboratory, Bar Harbor, ME, USA) with the Activity Suite and Respiratory Rate modules, in Allentown Discovery IVC racks (Allentown, Allentown, NJ, USA), without removing animals from the home cage or experimenter intervention. Verification, analytical validation and derivation of the measures have been described previously (Schaevitz et al., 2026). Briefly, each mouse is tracked continuously to yield activity (cm s⁻¹) and, for every second, is classified into one of four mutually exclusive states (active, inactive, locomotion or climbing) and, independently, as feeding, drinking or huddling. Three features of these definitions are relevant to the results reported here: huddling is scored only while a mouse is inactive; respiratory rate is measured only after at least 10 s of inactivity and therefore reflects resting respiratory rate; and no other measures are recorded while a mouse is undetected, so the remaining measures are computed from detected periods only. All 13 measures were analyzed in every study and are included in each study’s false discovery rate correction (Table S1). Four measures are presented in the figures: activity, feeding, huddling and respiratory rate. These represent distinct functional domains (locomotor, metabolic, social and thermoregulatory, and respiratory); the other locomotor measures (time active, locomotion, distance and climbing) largely duplicated activity.

### Cytokine profiling

Terminal plasma was collected from the GvHD and cachexia cohorts at the time of humane euthanasia for multiplex cytokine quantification. Samples were analyzed using MesoScale U-PLEX Th1/TH2 combo (mouse) measured on QuickPlex SQ 120 according to the manufacturer’s instructions. The panel comprised IFN-γ, IL-1β, IL-2, IL-4, IL-5, IL-10, IL-12p70, IL-13, KC/GRO (CXCL1), and TNF-α; the same panel was used for both models except that IL-4 was not analyzed in the cachexia cohort since most samples were below detection. Samples below the lower limit of detection were assigned 0 for statistical analysis. Samples above the upper limit of quantification was shown; this applied to KC/GRO in most allogeneic GvHD samples.

### Statistical analysis

Statistical analyses were performed in R v4.5.0 with lmerTest v3.2-1 and emmeans v2.0.4 and Prism (v9.4.1). Envision measures were summarized into 12-h bins aligned to the light (06:00-18:00) and dark (18:00-06:00) cycles. Home cage data recorded after an animal was removed from its cage were excluded. Each study day begins at the start of its light cycle (06:00) and ends at the end of its dark cycle (06:00 the next morning); dark-cycle bins are therefore referred to by the study day on which they begin. For huddle (% time huddled with cage-mates) in the cachexia study, data from singly housed mice were excluded, because huddling requires cage-mates. For each measure in each study, the light-cycle and dark-cycle bins were modelled separately. Each model was a linear mixed-effects model with treatment, time bin, and their interaction as fixed effects and random intercepts for cage and for animal nested within cage, to account for repeated measures on the same animals and for animals sharing a cage; the GvHD models also included a random intercept for replicate, within which cages were nested. Fixed effects were tested by type III analysis of variance with Satterthwaite-approximated denominator degrees of freedom. Each treatment group was then compared with its control group (syngeneic recipients for GvHD; vehicle for cachexia and LPS) within each time bin using estimated marginal means with Kenward–Roger-approximated degrees of freedom. P-values were adjusted using the Benjamini–Hochberg false discovery rate (FDR) procedure, across all measures, time bins and both cycles within each study for the contrasts, and across measures and cycles within each model term for the analyses of variance, and FDR < 0.05 was considered significant (*FDR < 0.05, **FDR < 0.01, ***FDR < 0.001). Models covered the light and dark cycles of days 0–5 for GvHD (6 bins each), the light cycles of days 0–30 and the dark cycles of days 0–29 for cachexia (31 and 30 bins), and the light cycles of days 0–7 and the dark cycles of days 1–6 for LPS (8 and 7 bins).

For display, time series were additionally smoothed with a centered 24-h moving average to remove light–dark oscillation; all statistical tests used the binned, unsmoothed data. In the GvHD study, body weight and BCS were analyzed with linear mixed-effects models with treatment, study day, and their interaction as fixed effects and random intercepts for replicate, cage and animal (animal nested in cage, cage nested in replicate), using Kenward-Roger degrees of freedom; allogeneic vs syngeneic contrasts on each day were adjusted for multiplicity using the multivariate t distribution. In the LPS study, body weight was analyzed in Prism using a mixed-effects model (REML) with treatment, time, and their interaction as fixed effects, followed by Dunnett’s comparisons with vehicle on each day. In the cachexia study, tumor volume was analyzed with a linear mixed-effects model with group, study day, and their interaction as fixed effects and a random intercept for animal, using Kenward-Roger degrees of freedom; each tumor-bearing group was compared with vehicle on each day, with FDR adjustment. Cytokine concentrations were compared between groups using two-sided Wilcoxon rank-sum tests with Benjamini–Hochberg FDR correction. Survival was estimated by the Kaplan–Meier method and compared using the log-rank test. Mice removed on day 2 with leg injuries and mice surviving to the end of the study were censored. Full model results for every measure are given in Table S1; per-bin contrasts are given in Tables S2, S7 and S11. Body weight, body condition score, cytokine, tumor volume and survival statistics are given in Tables S3, S4, S8 and S13. Where treatment effects were confined to specific periods, as after a single LPS injection, they are expressed in the treatment × time interaction rather than in the main effect of treatment; we therefore report interactions and post hoc contrasts, with main effects given in Table S1.

#### Individual-level analyses

Individual-level performance was assessed with a custom Python script (Python v3.13.18 with pandas v3.0.5, NumPy v2.5.3, SciPy v1.18.1, statsmodels v0.15.0 and openpyxl v3.1.5). Discrimination was quantified as the area under the receiver operating characteristic curve (AUC), the probability that a randomly chosen affected mouse has a lower value than a randomly chosen control. For GvHD (two replicates; n = 21 per group per replicate), AUCs for allogeneic versus syngeneic recipients were computed for each study day for dark- and light-cycle activity and feeding, body weight (percentage change from day 0) and BCS, separately for each replicate and for both combined, with 95% confidence intervals from 2,000 bootstrap resamples of cages within each group. For each measure and day, the threshold maximizing the Youden index was selected in replicate 1 and applied unchanged to replicate 2 as an independent test, with exact (Clopper–Pearson) 95% confidence intervals for sensitivity and specificity; within replicate 1, sensitivity and specificity were also estimated by leave-one-cage-out cross-validation. Whereas AUC measures whether allogeneic recipients generally had lower values than syngeneic recipients, applying the replicate-1 threshold unchanged to replicate 2 tests whether the same numerical cut-off holds in an independent experiment. For cachexia, analyses used the re-processed Envision export, in which no hours are excluded; dark cycles with fewer than 6 valid hours were dropped. Tumor-bearing mice were classified by the recorded reason for removal as systemic illness (low BCS, sickness or lethargy, or found dead) or local tumor criteria (tumor volume ≥1,500 mm³ or ulceration), with mice meeting both criteria classified as systemic illness; two mice removed on day 2 for leg injuries, one CT-26 and one vehicle, were excluded. Each mouse’s dark-cycle activity was expressed relative to its own mean over the dark cycles of days 6–13 (at least 4 valid dark cycles required), using only dark cycles that ended before removal. A decline was flagged when activity was more than 30% below baseline on two consecutive dark cycles from the day-14 dark cycle onward. The threshold, run length and start of the flag window were set before per-mouse outcomes were analyzed and were not tuned to them. Lead time was the interval from the morning on which the second flagged dark cycle ended to removal, and the false-alarm rate was the proportion of vehicle mice meeting the criterion. Robustness was assessed for thresholds of 20%, 30% and 40% and run lengths of two and three dark cycles (Table S9). Time-aligned AUCs compared each tumor-bearing mouse’s relative activity to a given number of dark cycles before removal with vehicle mice on the same dark cycle, with 95% confidence intervals from 2,000 bootstrap resamples of animals. Body weight was flagged from day 15 at a loss of at least 5% from its mean on days 7-14 and BCS from day 15 at the first score below 3.

#### Within-mouse analysis of activity against tumor burden

For each tumor-bearing mouse with home cage data, tumor volume was interpolated linearly between caliper measurements to give a value for each dark cycle, without extrapolation beyond the first and last measurement. Dark-cycle activity relative to each mouse’s own mean over the dark cycles of days 6–13 was modeled against tumor volume in a linear mixed-effects model with a random intercept for animal, and the slope on tumor volume was compared between endpoint classes by adding their interaction. A second model included both tumor volume and the number of dark cycles before removal. Residual activity was taken from the model containing tumor volume alone and summarized by dark cycle before removal within each endpoint class.

### Randomization, blinding and sample size

Mice were not randomly allocated to treatment In the GvHD and cachexia studies, cages were assigned to treatment by systematic blocking across the home cage rack, so that treatments alternated between adjacent positions and each treatment was distributed across rack columns and rows; assignment was further constrained by the number of instrumented cage positions available and, in the cachexia data, by the scheduled completion date. In the GvHD study, the two replicates used the same treatment at the same rack position with one exception, a single cage assigned to position F5 in replicate 1 and D5 in replicate 2. In the cachexia study, two cages were housed as positions other than those planned due to cage availability. In the LPS study, mice were not assigned by systematic blocking across the home cage rack.

No investigator or technician was blinded to treatment in either the GvHD or cachexia studies. Blinding was not considered feasible because treatment was apparent on routine handling and observation. Data collection by the home cage system was automated and independent of the observer, but clinical scoring, body weight, tumor measurement and the recorded reason for removal were all performed unblinded. The implications are considered in the Discussion.

For the all studies, sample size was based on an assumed effect size (Cohen’s f) of 0.45, derived from the study design, anticipated response variability, and previous findings, with a significance level of α = 0.05 and 80% power (1 − β = 0.80).

### Use of artificial intelligence tools

Large language model tools (Claude, Anthropic; ChatGPT, OpenAI) were used during manuscript preparation. These tools assisted with developing the conceptual framing of the manuscript, mapping results to figures, drafting and editing text, checking consistency between the text, figures and statistical outputs, formatting the manuscript and references to journal requirements, and compiling supplementary statistical tables from author-generated analysis outputs.

Claude was additionally used to generate Figure S2 and panels D and E of Figure 2 from author-generated data; to perform the confirmatory analyses reported in those panels, comprising Kaplan–Meier survival with a log-rank test and per-timepoint group comparisons with Benjamini–Hochberg or Holm correction; to independently reproduce selected linear mixed-effects estimates as a cross-check on the authors’ analyses; and to assemble, verify and de-identify the associated data and code repository, including confirming that the deposited scripts reproduce the reported values from the deposited data.

The primary statistical analyses underlying the reported results were designed and performed by the authors in R. AI tools were not used to design experiments or choose which analyses to report. All AI-assisted content was reviewed, revised and verified by the authors, who take full responsibility for the content of this manuscript.

## Acknowledgements

We thank members of the JAX Xenograft and Live Imaging Services (Jennifer Sargent, Mark Warner, Shawnna Farley), Clinical Chemistry (Steven Cicicotte) and Flow Cytometry services (Krystal-Leigh Brown), and the Kumar Lab for their contributions to the GvHD and cachexia studies, and Madison Raza for logistical support.

## Data and resource availability

All data and analysis code generated in this study are publicly available in a single Zenodo deposit at https://doi.org/10.5281/zenodo.24987457. The deposit comprises hourly home cage measures for all three models, body weight and body condition scores, tumor measurements, terminal plasma cytokine concentrations, cage allocation plans, an animal-level metadata table covering all 192 animals, a data dictionary defining every variable in every file, and the code that reproduces every table and figure in the article and its supplement. The Envision home cage monitoring platform is a commercial product of The Jackson Laboratory; information on access is available at https://www.jax.org/envision.

---

**Fig. S1.**
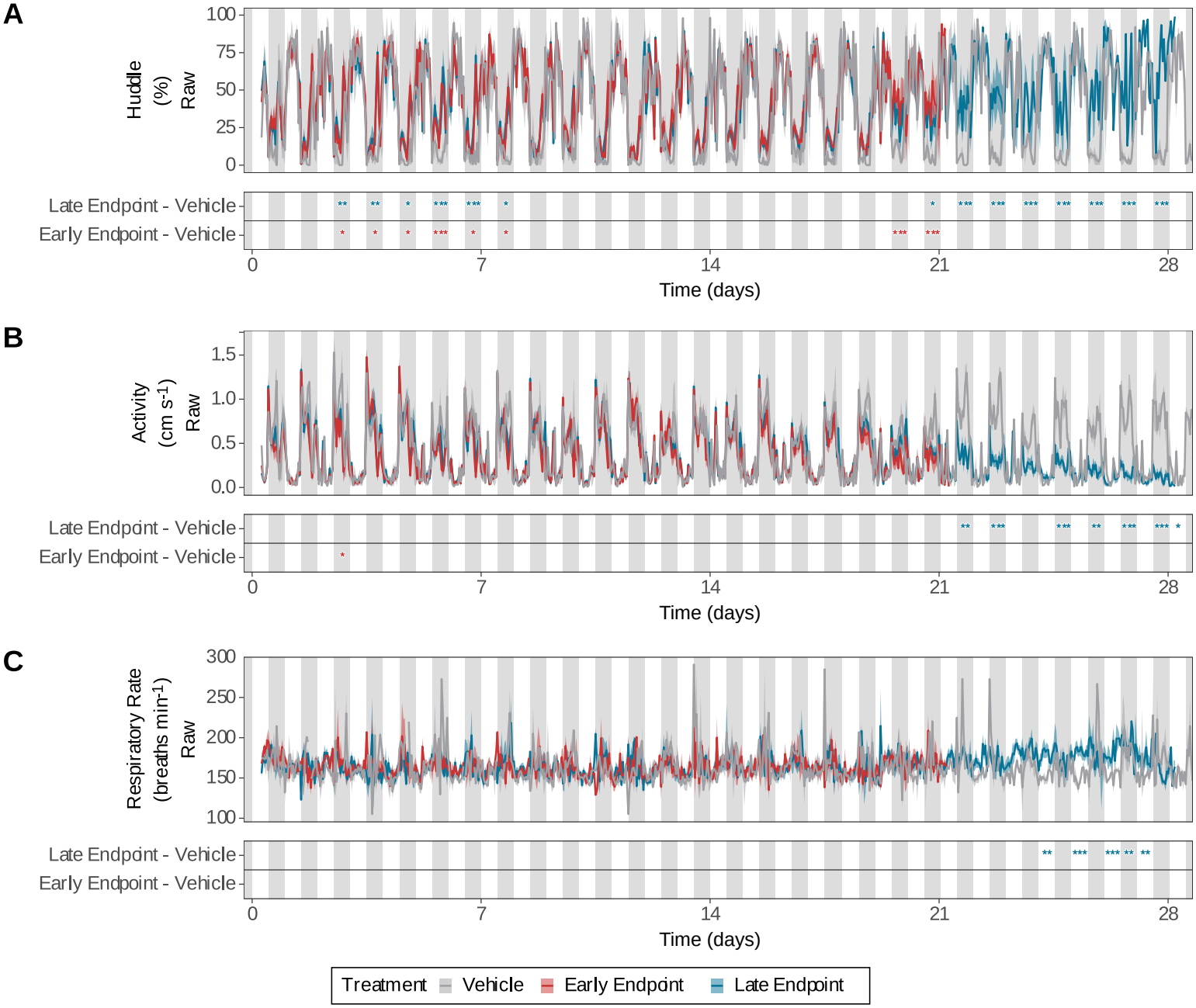
Cachexia model: raw hourly home cage traces. (A) Time spent huddled with cage mates (%; singly housed mice excluded), (B) activity (cm s⁻¹), and (C) respiratory rate (breaths min⁻¹) in vehicle, early-endpoint, and late-endpoint groups, shown as hourly means ± s.e.m. These are the unsmoothed data underlying the 24-h moving averages in Fig. 2A–C. Grey shading marks dark cycles; the x-axis shows study day. Asterisks in the strips beneath each panel mark differences from vehicle within 12-h light/dark bins, as in Fig. 2 (linear mixed-effects model with estimated marginal means; *FDR < 0.05, **FDR < 0.01, ***FDR < 0.001). n = 15 late-endpoint and 12 early-endpoint mice (27 CT-26 mice in 10 cages) and 6 vehicle mice in 2 cages.

**Fig. S2.**
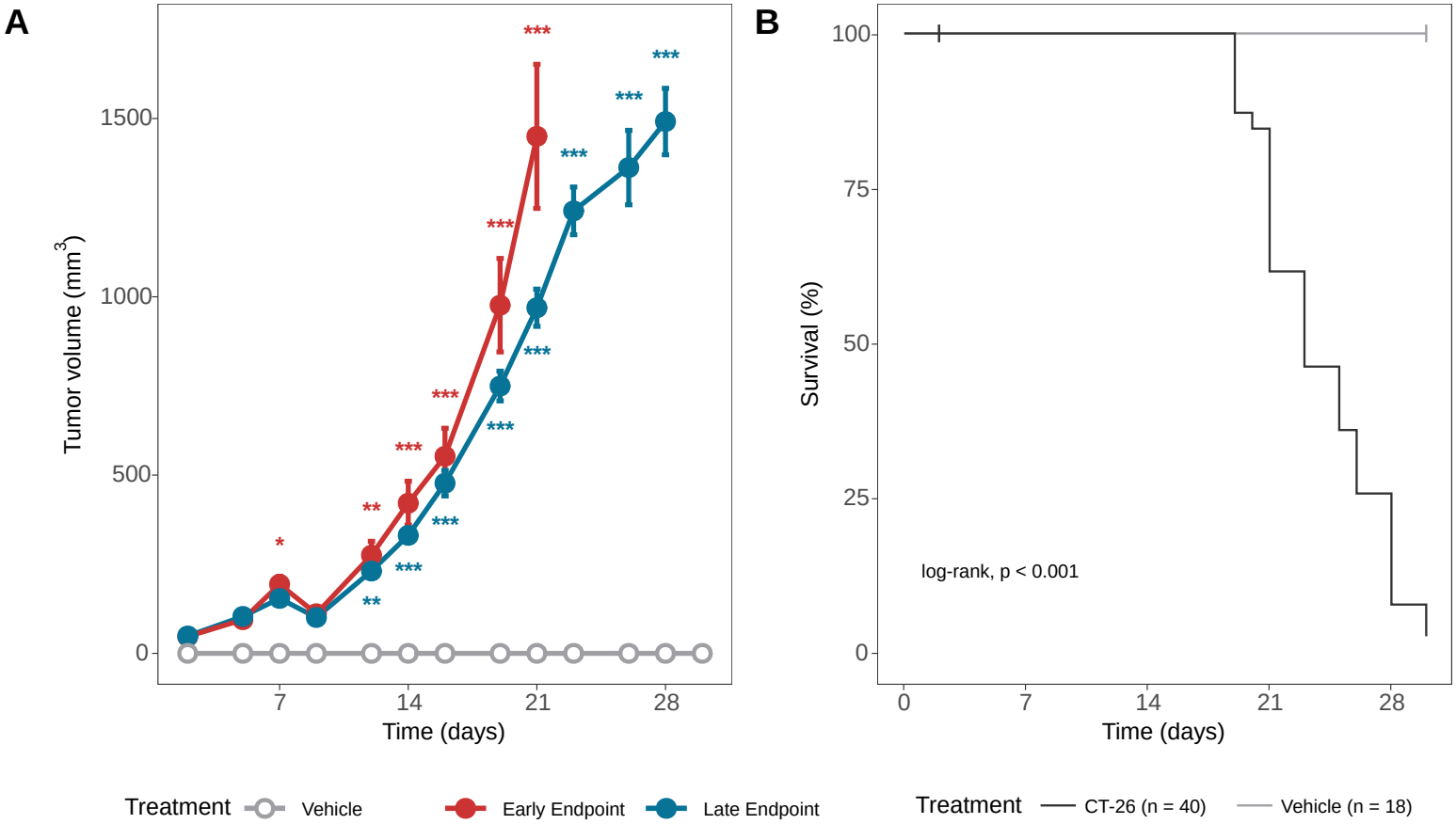
Cachexia model: tumor growth and survival. (A) Tumor volume (mm³) in vehicle, early-endpoint, and late-endpoint groups (mean ± s.e.m.); asterisks mark differences from vehicle (linear mixed-effects model with FDR-adjusted contrasts; *FDR < 0.05, **FDR < 0.01, ***FDR < 0.001). (B) Kaplan–Meier survival of CT-26-engrafted (n = 40) and vehicle (n = 18) mice; tick marks indicate censored animals (two mice removed on day 2 with leg injuries, and mice surviving to the end of the study, comprising all 18 vehicle mice and one CT-26 mouse whose tumor remained below 1,500 mm^3^; log-rank test, χ²(1) = 41.69, p < 0.001). Tumor growth includes 24 late-endpoint and 15 early-endpoint mice. Individual tumor volumes are given in Table S8.

